# MMP-2 endocytosis contributes to reduced angiogenesis and syndecan-4 shedding under hypoxia

**DOI:** 10.64898/2026.12.08.772211

**Authors:** Amena Butt, Kévin Bassand, Meriem Naïm, Jessica Bamba-Funck, Hanna Hlawaty, Oualid Haddad, Nesrine Mouhoubi, Olivier Oudar, Nathalie Charnaux, Emilie Boncoeur, Valérie Besnard, Christelle Laguillier, Angela Sutton

## Abstract

Syndecans (SDC) are heparan sulfate proteoglycans (HSPG) expressed at the cell membrane, orchestrating endothelial cell behavior by the regulation of the balance between cell adhesion and cell migration. Major constituents of the glycocalyx, including SDC are shedded from the vascular endothelial surface under hypoxia. Angiogenesis is a hallmark of the vascular response to hypoxia, and should be increased after ischemic vascular diseases. However, the real effect of hypoxia on endothelial cells and their subsequent responses are still sources of controversy. The aim of this work was to evaluate (i) the influence of hypoxia on SDC-4 expression and localization in rat aorta and in Human Umbilical Vein Endothelial cells (HUVECs), (ii) the mechanism of hypoxia-induced regulation of SDC-4 ectodomain shedding, (iii) the role of SDC-4 in hypoxia-induced modulation of HUVECs migration and vascular network formation. Altogether, our findings indicated that hypoxia affects localization and levels of SDC-1 or SDC-4 proteins within rat aorta. Our results highlighted the role of hypoxia in *SDC-4* expression regulation in HUVECs both at a transcriptional level through HIF-2α stabilization and at a protein level by MMP-2 endocytosis, reducing MMP-2 activity and therefore SDC-4 shedding. However, SDC-4 was not involved in the reduced angiogenesis observed under hypoxia. A comprehensive understanding of the mechanisms governing SDC-4 expression and its distribution across mRNA, cytosolic, membrane-bound, and shed protein pools may open new avenues for therapeutic intervention in ischemic vascular diseases.

## 1 Introduction

The luminal surface of endothelial cells is covered by a hydrated polyanionic gel, the glycocalyx, which shapes how vascular cells sense and respond to their environment (Aplin et Nicosia 2016). Among its major constituents are heparan sulfate proteoglycans (HSPG), a family that includes the four syndecans (SDC), membrane proteoglycans widely expressed across mammalian cell types (Tkachenko et al. 2005). Their heparan sulfate chains concentrate a broad range of ligands at the cell surface, from adhesion molecules to growth factors and cytokines, positioning SDC as coordinators of the balance between cell adhesion and migration (Bernfield et al. 1999). Within this family, SDC-4 is carried more specifically by endothelial cells, whereas SDC-1 is expressed more broadly across vascular cell types (Vuong et al. 2015), making SDC-4 a particularly relevant candidate for probing an endothelial-intrinsic response to hypoxic stress.

Cell surface SDC expression reflects a balance between transcription-translation and ectodomain shedding, a proteolytic cleavage carried out mainly by matrix metalloproteinases (MMPs) such as MMP-2 and MMP-9 (Manon-Jensen et al. 2013). This shedding is increased in numerous pathological conditions and is now considered a marker of glycocalyx dysfunction (Chappell et al. 2009; Brule et al. 2006). The shed ectodomain retains its heparan sulfate chains and can therefore compete with membrane-bound SDC for the same ligands, including VEGF and the CC-chemokine Regulated upon Activation, Normal T-cell Expressed and Secreted (RANTES/CCL5), whose pro-angiogenic activities depend on their binding to SDC and GAG (Suffee et al. 2017). While the transcriptional control of MMPs is well characterized, their activity can also be regulated after secretion. Endocytosis has already emerged as a mechanism controlling MMP-2 availability at the cell surface independently of its transcript levels (Yu et al. 2017), raising the possibility that SDC shedding is not governed by transcription alone.

Hypoxia, a hallmark of ischemic vascular disease, is generally described as promoting shedding of glycocalyx components (Becker et al. 2015) and would therefore be expected to favor angiogenesis, the vascular response classically triggered by oxygen deprivation. Nevertheless, this relationship remains disputed. Increasing oxygenation potentiates VEGF-induced angiogenesis (Aplin et Nicosia 2016), yet hypoxia itself fails to trigger an angiogenic response in aortic ring, vena cava explant, or isolated endothelial cell models (Aplin et Nicosia 2016). Interestingly, the SDC-4 promoter contains a putative hypoxia responsive element (HRE) (Fujita et al. 2014), suggesting that this syndecan could act as a direct link between hypoxic signaling and endothelial cell behavior. To distinguish the contribution of vascular wall cell heterogeneity from mechanisms intrinsic to endothelial cells, we combined an *ex vivo* rat aorta model, which preserves native tissue architecture, with an *in vitro* Human Umbilical Vein Endothelial Cell (HUVECs) model. This work aimed to investigate the effect of hypoxia on SDC-4 expression and localization in HUVECs and rat aorta tissue, to identify the mechanism underlying the modulation of its shedding, and to evaluate its functional contribution to HUVECs migration and vascular network formation.

## 2 Materials and methods

### 2.1 *Ex-vivo* hypoxia treatment of rat aorta

Animal care was carried out in accordance with the European Communities Council Directive 2010/63/EU and French law. Abdominal aortas were obtained from euthanized 3-week-old Wistar rats (Janvier Labs, Le Genest-Saint-Isle, France) and cultured in endothelial basal medium (EBM-2, Lonza, Levallois-Perret, France) supplemented with 10% FCS. Aortas were cut into 5-mm rings and placed under normoxia (21% O_2_, 5% CO_2_, 74% N_2_) or hypoxia (1% O_2_, 5% CO_2_, 94% N_2_) in a humidified incubator for 24 h. Oxygen levels were monitored using an oximeter (GOX-100T, Baker Ruskinn).

### 2.2 Cell culture

Human umbilical vein endothelial cells (HUVECs; CRL-1730, ATCC) were cultured as previously described (Haddad et al. 2015).

### 2.3 Cell treatment

Twenty-four hours before treatment, HUVECs were seeded in culture plates and assigned to a normoxic (21% O_2_) or a hypoxic (1% O_2_) group. Normoxic cells were maintained at 21% O_2_, 5% CO_2_, 74% N_2_ in a humidified incubator. Hypoxic conditions were achieved using a humidified hypoxia chamber (Baker Ruskinn, Maine, USA), in which atmospheric air was replaced by a gas mixture of 1% O_2_, 5% CO_2_, and 94% N_2_, regulated using an oximeter (GOX-100T, Baker Ruskinn).

Because CoCl_2_ inhibits prolyl hydroxylases, it was used as a positive control to mimic the effects of hypoxia (Befani et al. 2013); cells were treated with 150 µM CoCl_2_ for 4 h.

In separate experiments, cells were treated with endocytosis inhibitors in serum-free medium for 24 h under normoxic or hypoxic conditions: cytochalasin D (100 µM; C8273, Sigma-Aldrich, Saint-Quentin-Fallavier, France), filipin (1 µg/mL; F9765, Sigma-Aldrich), or dynasore (80 µM; D7693, Sigma-Aldrich) (Marinval et al. 2016).

To assess the roles of SDC-4 and HIF-2α in migration and 2D-angiogenesis, a small interfering RNA (siRNA) strategy was used. Sense and antisense 21-nt single-stranded oligonucleotides specific to SDC-4 were chemically synthesized and HPLC-purified (Eurogentec, Angers, France). The siRNA sequences targeting SDC-4 were designed as follows: forward, 3’GUUGUCCAUCCCUUGGUGC5’; reverse, 5’GCACCAAGGGAUGGACAAC3’. Double-stranded RNAs were generated by mixing equimolar amounts (100 µM) of sense and antisense single-stranded RNAs in annealing buffer (Eurogentec) for 2 min at 94°C, followed by a 2 h incubation at room temperature. HUVECs were transfected with SDC-4 siRNA in serum-free medium using Lipofectamine 2000 (Invitrogen, Cergy-Pontoise, France) for 6 h, after which complete medium was added and cells were cultured for a further 48 h. The final siRNA concentration was 50 nM. The same protocol was used to silence HIF-2α, using a commercial siRNA (s4699, Thermo Fisher Scientific, France) at a final concentration of 10 nM. A non-specific siRNA (Eurogentec) was used as a scrambled negative control in each experiment. Cells transfected with SDC-4 siRNA, HIF-2α siRNA, or scrambled siRNA were subjected to hypoxia treatment 2 days post-transfection.

siRNA sequences targeting MMP-2 were as follows: forward, GACAAAUUCUGGAGAUACA; reverse, UGUAUCUCCAGAAUUUGUC. Double-stranded RNAs were generated by mixing equimolar amounts (50 µM) of sense and antisense single-stranded RNAs in annealing buffer (Eurogentec) for 2 min at 94°C, followed by a 2 h incubation at room temperature. HUVECs were transfected in serum-free medium supplemented with Interferin siRNA transfection reagent and either 100 nM scrambled negative control RNA or MMP-2 siRNA (Eurogentec), according to the manufacturer’s instructions, and were subjected to hypoxia treatment 2 days post-transfection.

### 2.4 Immunohistochemistry of rat aorta

Aortic rings were fixed in 4% paraformaldehyde (Sigma-Aldrich) embedded in paraffin, and seven µm-paraffin sections were realized for immunohistochemistry. A microwave antigen-retrieval technique was performed using citrate buffer at pH 6. Sections were pretreated with 3% H_2_O_2_ for inactivation of endogenous peroxidases and then blocked in 4% normal horse serum for 2 h before incubation with the anti-SDC-1 DL101 (Santa Cruz) or anti-SDC-4 H140 primary antibody (Santa Cruz) overnight at 4°C. After being rinsed, tissue sections were incubated with either biotinylated horse anti–mouse IgG or biotinylated goat anti–rabbit IgG (7.5 µg/ml; Vector Laboratories, Burlingame, USA) for 30 min and detected with an avidin-biotin peroxidase complex detection kit (Vectastain Elite ABC kit; Vector Laboratories) using nickel-diaminobenzidine as a substrate. The precipitation reaction was enhanced with Tris-cobalt, and the sections were counterstained with 0.1% of nuclear fast red. Digital photos were taken using phase contrast microscopy with high-resolution camera (OLYMPUS CK40).

### 2.5 mRNA extraction and reverse transcription

Total mRNA from rat aorta or from human endothelial HUVECs cultured in normoxic or under hypoxic condition were extracted using RNeasy Plus Mini Kit (Qiagen, Courtaboeuf, France) following the manufacturer’s instructions. The eluted RNA was quantified by using a Biospec-Nano (Shimadzu, Noisiel, France) at 260 nm. Extracted RNA was reverse transcribed into complementary DNA with High Capacity cDNA Reverse transcription kit (Applied Biosystems, Thermofisher Scientific, Brébières, France).

### 2.6 mRNA expression in rat aorta or in HUVECs

Resulting cDNA samples were amplified by quantitative polymerase chain reaction (PCR) in 48-well plates in triplicate with Taqman universal PCR master mix (Applied Biosystems, Thermofisher Scientific) on StepOne System qPCR (Applied Biosystems, Thermofisher Scientific). *SDC-1* and *SDC-4* mRNA expression in rat aorta were determined with specific primers for *SDC-1* (Rn01469776_m1) or *SDC-4* (Rn00561900_m1) purchased from Thermofisher. The quantification levels for each transcript were calculated by the ΔΔCt method by normalizing to actin gene with specific primers (Rn00667869_m1).

Specific mRNA expression in HUVECs were determined with specific primers for *ADAM17* (Hs01041915_m1); *EXT1* (Hs00609162_m1); *EXT2* (Hs00181158_m1); *HIF-1*α (Hs00936368_m1); *HIF-2*α (Hs01026149_m1); *HPSE* (Hs00180737_m1); *MMP-1* (Hs00899658_m1); *MMP-2* (Hs0154872_m1); *NDST1* (Hs00925442_m1); *SDC-1* (Hs00896423_m1); *SDC-4* (Hs01120909_m1); *SULF2* (Hs01016480_m1); *TIMP2* (Hs01091317_m1); *VEGF* (Hs00900055_m1) purchased from Thermofisher. The quantification levels for each transcript were calculated by the ΔΔCt method by normalizing to *18S* (Hs03003631_g1).

### 2.7 SDC shedding in rat aorta

Rat aortas were submitted to hypoxia or normoxia for 24 h in serum-free media. The conditioned medium was collected and total proteins quantified using the Bradford assay (Thermo scientific, Waltham, USA). Otherwise, for *in vitro* experiments, 10^5^ cells were seeded on a 6-well plate in 1 mL. After 24 h of hypoxia treatment, conditioned medium was collected from HUVECs and was treated for 2 h at 37°C, with a mix containing heparinases extracted from *Flavobacterium heparinum* purchased from Sigma-Aldrich, (heparinase I: 20 mU, reference H2519 and heparinase III: 10 mU, reference H8891), and chondroïtinase ABC from *Proteus vulgaris* (33 mU, Sigma-Aldrich). After coating under vacuum of conditioned media on PVDF membranes (Biosciences) in immunoblot apparatus (Slot blot, Amersham Biosciences, Orsay, France), the membrane was incubated with PBS-Tris 10 mM pH=7.4, fixed with Tris 250 mM, glycine 96 mM, ethanol 20% for 1 h at room temperature. Membrane blocking was performed by its overnight incubation at 4°C in PBS-BSA 3%-non-fat dry milk 3%-Tween 20 0.5%. Immunodetection of SDC was performed by membrane incubation for 2 h at room temperature with primary antibodies at 0.8 µg/ml: anti-SDC-1 mAb DL101 (Santa Cruz), or anti-SDC-4 H140 (Santa Cruz), or with their respective isotypes (mouse IgG1 or IgG2a from R&D respectively) after washing step with PBS-BSA 0.2%. Dot blots labelled with primary antibodies were revealed with HRP-conjugated mouse or rabbit IgG secondary antibodies (DAKO) for 1 h at room temperature and chemiluminescence detection using a Chemidoc apparatus and the Image Lab 4.2 software (Bio-Rad).

### 2.8 Analysis of SDC-1 and SDC-4 membrane expression

SDC-1 and SDC-4 at endothelial cell membrane were assessed by the use of anti-SDC-1 or anti-SDC-4 specific antibodies. Anti-SDC-4 (AF2918) and anti-SDC-1 (AF2780) were purchased from R&D systems. HUVECs were cultured in normoxic or under hypoxic condition for 24 h, washed twice with ice-cold PBS, and fixed with 1% paraformaldehyde for 20 min at 4°C, washed with PBS-BSA 0.1% and incubated with PBS-BSA 1% for 1 h at 4°C. Next, the cells were exposed to primary antibodies (at 10 µg/mL) for 1 h at 4°C in PBS-BSA 0.1% solution. Then cells were washed twice with PBS-BSA 0.1% and exposed with secondary antibody conjugated with Alexa fluor 488 (at 10 µg/mL) protected from light for 30 min at room temperature. The cells were analysed with a FACScan (Becton Dickinson, Le Pont de-Claix, France).

### 2.9 *In vitro* 2D-Angiogenesis Assay

1.10^4^ cells/well were seeded on 96-well plates coated with Matrigel, incubated in culture medium without FCS and placed in normoxia or hypoxia treatment for 6 h at 37°C. Phase contrast microscopy coupled with a camera (Nikon^©^ Coolpix 8400) allowed vascular network photographies. The number of meshes were evaluated using image J analysis system. (Open Source, ImageJ ver 1.47r, National Institutes of Health, Bethesda, MD, USA).

### 2.10 Analysis of cell migration

HUVECs migration assays were performed using Bio-coat cell migration chambers (Corning, Bedfort, USA). Briefly, inserts were coated with fibronectin (100 µg/mL, Corning) overnight at 4°C and saturated for 1 h at 37°C with DMEM-BSA 1%. 5.10^4^ cells were placed in the upper chamber with DMEM-BSA 0.1% and allowed to migrate towards the lower chamber where 500 µL ECBM-2 supplemented with 12% FCS was added. After 24 h in normoxia or hypoxia, cells migrated through the porous membrane were stained with Mayer’s hemalun (Sigma Aldrich). Cells were photographed using a phase contrast microscopy coupled with a camera (Nikon^©^ Coolpix 8400) and counted by using image J analysis system (Open Source, ImageJ ver 1.47r, National Institutes of Health, Bethesda, MD, USA).

### 2.11 Analysis of HIF-1α and HIF-2α levels

1.10^6^ HUVECs were washed twice, scraped in ice-cold PBS, and centrifuged at 1100 g for 2 min at 4°C. The pellet was resuspended in 50 µL of ice-cold lysis buffer containing 75 mM Tris/HCl (pH 6.8), 10% glycerol, 2% SDS, 10 µM MG132, 1 mM Na_3_VO_4_, 1 mM PMSF, and protease inhibitors (1%) and quick freezed in liquid nitrogen, sonicated and kept on ice for 30 min. Cell lysates were then centrifuged at 600 g for 5 min at 4°C. The supernatant containing total intracellular protein was removed, and quantified using the Bradford assay (Thermo scientific, Waltham, USA). Equal amounts of protein (80 µg for HIF-1 and 2α analysis in Laemmli buffer containing 1% β-mercapto-ethanol) were separated by sodium dodecyl sulfate-polyacrylamide gel electrophoresis (SDS-PAGE). The proteins were transferred onto polyvinylidene difluoride (PVDF) membranes (Biosciences, Le Pont de Claix, France). After 1 h blocking at room temperature, membranes were incubated with primary antibodies overnight at 4°C. The primary antibodies used were: anti-HIF-1α antibody (mouse monoclonal, 1:500, NB-100-105, Novus, Lille, France); anti-HIF-2α antibody (Rabbit polyclonal, 1:500, NB-100-122, Novus). Horseradish peroxidase–labelled secondary antibodies were from Dako (Trappes, France). The signals for actin were detected by using an ECL kit (Thermo Scientific) and the signals for HIF proteins were detected by using a super signal west fento maximum sensitivity substrate (Thermo Scientific). The membranes were re-incubated with an anti-actin rabbit polyclonal antibody (1:500, Santa Cruz). Detection was achieved using chemo-luminescence and visualized using the ChemiDoc MP Imaging System (BioRad, Marnes-la-Coquette, France).

### 2.12 Analysis of MMP-2 levels in conditioned media

After 48 h of transfection with siRNA as described above, HUVECs were serum-deprived for 24 h, cultured in normoxic or hypoxic conditions for 24 h. Conditioned media diluted with sample buffer (62.5 mM Tris-HCl, 2% (w/v) SDS, 10% (w/v) glycerol) was loaded on a 9% acrylamide gel with 2.5 mg/ml gelatine as substrate. After electrophoresis, protein renaturation was realized with 30 min incubation at room temperature in a buffer containing SDS 2% and Triton X-100 5%, two times. Then, incubation in Tris-HCl 50 mM pH 7.8-CaCl_2_ 10 mM for 19 h at 37°C, gel staining with Coomassie brilliant blue 0.45% and image acquisition with ChemiDoc MP Imaging System (BioRad) allowed detection of gelatinolytic activity.

### 2.13 Statistics and reproducibility

All results are expressed as mean ± SEM from at least three independent experiments (exact n values are indicated in the corresponding figure legends). Normality of data distribution was systematically assessed to determine whether parametric or non-parametric tests were appropriate. For comparisons between two groups, an unpaired two-tailed Student’s t-test was used for normally distributed data, and a Mann-Whitney test was used for non-normally distributed data. For comparisons involving more than two groups or two factors, a two-way ANOVA followed by an appropriate post-hoc test was used. Statistical significance was defined as *p* < 0.05. Statistical analyses were performed using GraphPad Prism software.

## 3 Results

### 3.1 Hypoxia altered SDC-1 and SDC-4 expression and localization in rat aorta

As hypoxia is known to induce shedding of glycocalyx components in various vascular pathologies, we first want to determine how hypoxia affects SDC-1 and SDC-4 expression, localization, and shedding in an intact vascular tissue. Rat aortas were submitted *ex vivo* to hypoxia or normoxia for 24 h, allowing us to preserve the native architecture and cellular heterogeneity of the vessel wall, including endothelial cells, smooth muscle cells (SMC) and fibroblasts. Adventitia (A), media (M) and intima were identified according to hematoxylin-eosin staining and to GSL-1 and α-SMA immunolabelling, specific markers of endothelial cells and vascular SMC, respectively (**Figure 1A**). SDC-1 appeared to be mainly expressed in the intima and media under normoxia, and seemed not to be affected under hypoxia. SDC-4 was predominantly expressed in the intima and adventitia under normoxic conditions, whereas under hypoxia, its expression appeared more prominent in the media. This shift was more pronounced for SDC-4 localization than that observed for SDC-1. At the transcriptional level, while SDC-1 mRNA levels were unchanged, SDC-4 mRNA levels were significantly increased by 3.3 ± 0.3-fold in rat aorta exposed to hypoxia for 24 h compared to normoxic control (**Figure 1B**). As SDC ectodomain shedding releases soluble proteoglycan fragments that retain their glycosaminoglycan chains and can compete with membrane-bound SDC for ligand binding, we next assessed whether hypoxia also affected SDC-1 and SDC-4 shedding into the conditioned medium. SDC-1 shedding was significantly increased under hypoxia, whereas SDC-4 shedding showed a non-significant increasing trend (**Figure 1C and 1D**).

**FIGURE 1.**
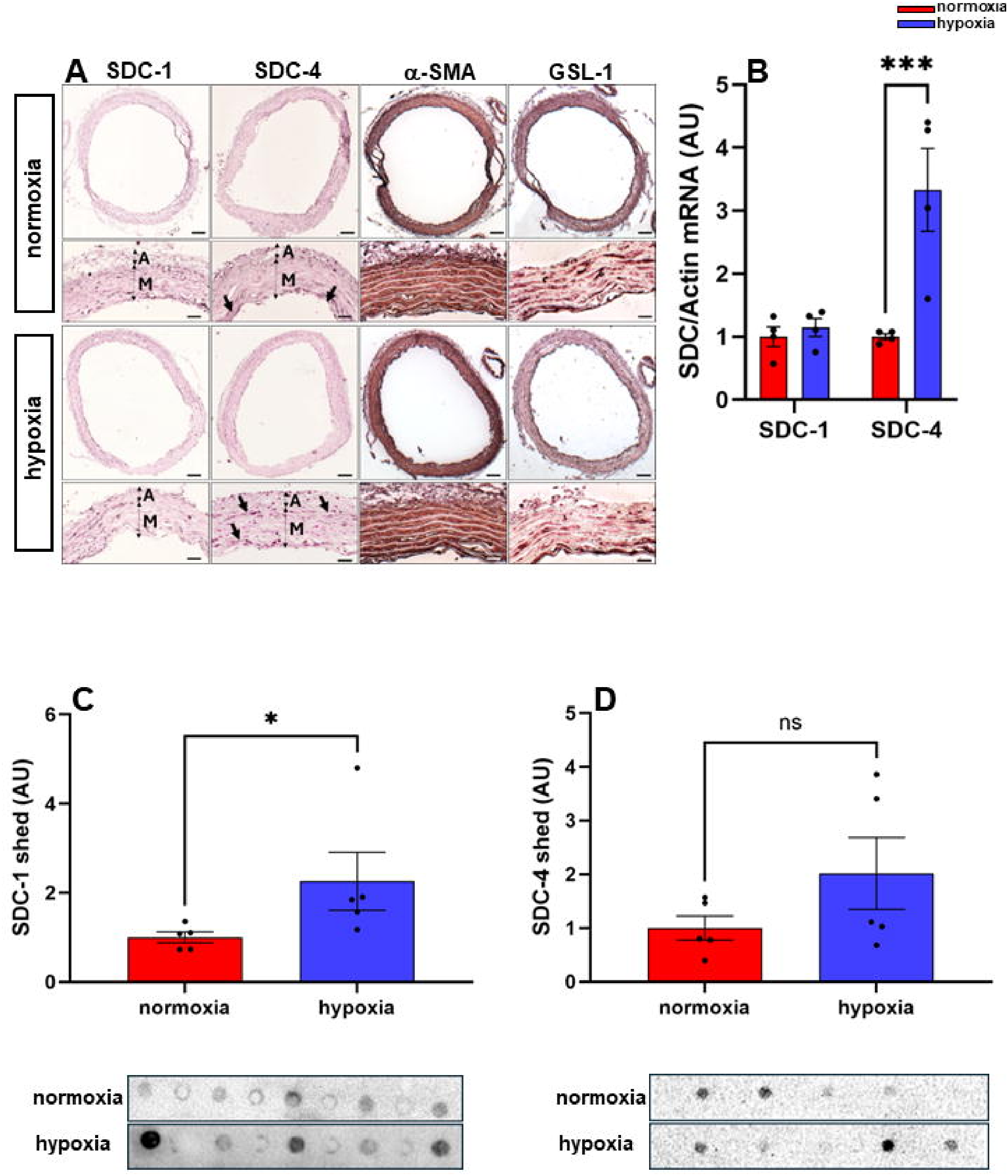
Hypoxia alters syndecan localization and expression in rat aorta. (A) Immunohistochemistry on rat aortic cross-sections under normoxia or after 24 h of hypoxia, stained for syndecan-1 (SDC-1), syndecan-4 (SDC-4), α-smooth muscle actin (α-SMA, smooth muscle cell marker), and GSL-1 lectin (endothelial marker). Upper panels: overview of the vessel wall; lower panels: higher-magnification views of the wall. Arrows indicate SDC-4 staining in the media (M) and adventitia (A). Scale bars: 150 µm (overview) and 20 µm (magnified view). (B) RT-qPCR quantification of SDC-1 and SDC-4 mRNA in rat aorta under normoxia (red) and hypoxia (blue), normalized to actin and expressed in arbitrary units (AU). (C-D) Dot-blot quantification of SDC-1 and SDC-4 shedding in conditioned medium from rat aorta under normoxia and hypoxia. Representative dot blots shown below. Data are expressed as mean ± SEM, n = 4-5 per group. Statistical significance was determined by unpaired two-tailed Student’s t-test or Mann-Whitney test for normally and non-normally distributed data, respectively. *p < 0.05; ***p < 0.001; ns, not significant.

Altogether, these results indicate that hypoxia differentially regulates SDC-1 and SDC-4 in rat aorta. Indeed, SDC-4 is predominantly affected at the transcriptional and localization level, whereas SDC-1 is predominantly affected at the shedding level. Given the more pronounced redistribution of SDC-4 toward the media under hypoxia, we focused our subsequent *in vitro* experiments on SDC-4, using human umbilical vein endothelial cells (HUVECs) to dissect the molecular mechanisms underlying its regulation.

### 3.2 Hypoxia differentially regulates SDC-1 and SDC-4 expression and shedding in HUVECs

To determine whether hypoxia directly regulates SDC-1 and SDC-4 expression in endothelial cells, independently of the other cell types present in the aortic wall, and to characterize the kinetics of this regulation, HUVECs were exposed to hypoxia for 4, 8, 16 or 24 h. SDC-1 mRNA levels were significantly decreased by 41 ± 2% and by 29 ± 8% after 16 h and 24 h of hypoxia, respectively (**Figure 2A**), while SDC-4 mRNA levels increased progressively with hypoxia duration, reaching a significant increase by 4.6 ± 1.1-fold at 24 h compared to normoxic condition. (**Figure 2B**). SDC-1 and SDC-4 mRNA were thus regulated in opposite directions by hypoxia, further supporting the idea that these two proteoglycans fulfil distinct rather than redundant functions in the endothelial response to oxygen deprivation.

**FIGURE 2.**
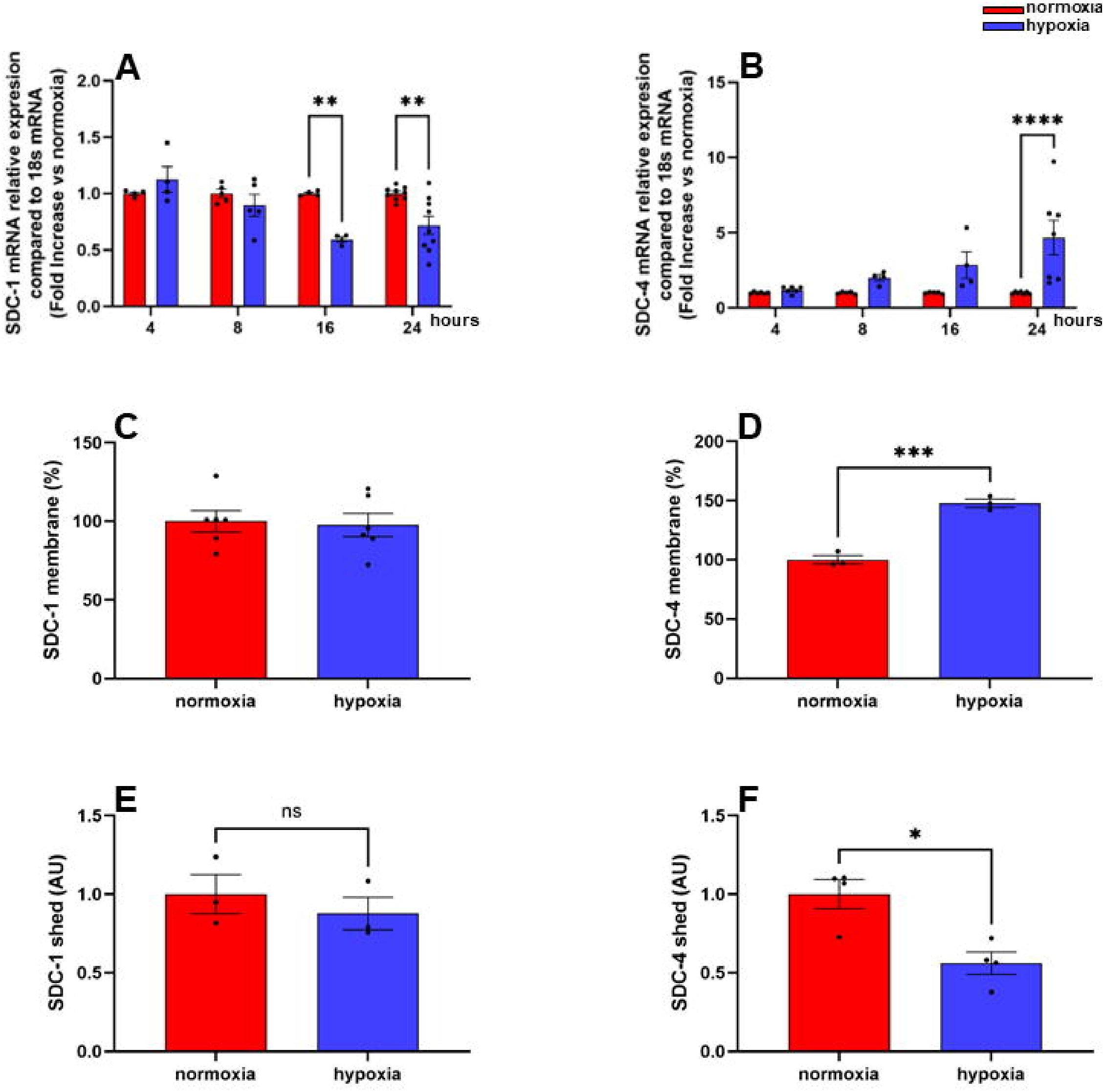
Hypoxia differentially regulates SDC-1 and SDC-4 expression and shedding in HUVECs. (A-B) RT-qPCR quantification of SDC-1 (A) and SDC-4 (B) mRNA in HUVECs under normoxia (red) and hypoxia (blue) at 4, 8, 16, and 24 h, normalized to 18S mRNA and expressed as fold increase vs normoxia. (C-D) Flow cytometry quantification of SDC-1 (C) and SDC-4 (D) membrane expression in HUVECs after 24 h of normoxia or hypoxia, expressed as percentage relative to normoxia. (E-F) Dot-blot quantification of SDC-1 (E) and SDC-4 (F) shedding in conditioned medium from HUVECs after 24 h of normoxia or hypoxia, expressed in arbitrary units (AU). Data are expressed as mean ± SEM, n = 3-9 per group. Statistical significance for (A-B) was determined by two-way ANOVA with post-hoc test; statistical significance for (C-F) was determined by unpaired two-tailed Student’s t-test or Mann-Whitney test for normally and non-normally distributed data, respectively. *p < 0.05; **p < 0.01; ***p < 0.001; ****p < 0.0001; ns, not significant.

As mRNA levels do not necessarily reflect the amount of protein available at the cell surface to engage in ligand binding and signaling, we next assessed SDC-1 and SDC-4 membrane expression by flow cytometry. Despite the decrease in its mRNA level, SDC-1 membrane expression remained unaffected by hypoxia (**Figure 2C**). SDC-4 membrane expression, on the other hand, was significantly increased by 48 ± 3% after 24 h of hypoxia as compared to normoxia (**Figure 2D**), confirming that its transcriptional induction translates into greater availability at the cell surface.

Finally, since SDC function depends on the balance between membrane retention and ectodomain shedding, we evaluated the shedding of SDC-1 and SDC-4 into the conditioned medium. SDC-1 shedding was unaffected by hypoxia (**Figure 2E**), whereas SDC-4 shedding was significantly decreased by 44 ± 7% compared to normoxic condition (**Figure 2F**).

To determine whether this SDC-4-dominated shift reflects a broader remodeling of the HS biosynthetic and degradative machinery, or is specific to SDC-4 itself, we measured the mRNA expression of GAG-modifying enzymes, namely the chain-elongating enzymes EXT-1 and EXT-2, the sulfation enzyme NDST1, the endosulfatase SULF-2, and the degrading enzyme HPSE, at the same hypoxia time points. VEGF mRNA, used as a positive control of the hypoxic response, was significantly increased, confirming the efficacy of the hypoxia protocol. Among the GAG-modifying enzymes tested, only NDST1 mRNA was significantly decreased, and only after 24 h of hypoxia; whereas EXT-1, EXT-2, SULF-1, SULF-2 and HPSE mRNA levels remained unchanged throughout the time-course (**Supplementary Figure 1**).

Altogether, these results show that hypoxia regulates SDC-1 and SDC-4 through distinct and largely opposite mechanisms in HUVECs. SDC-1 is affected at the transcriptional level without any consequence on its membrane pool, whereas SDC-4 is affected both transcriptionally and at the membrane level. The increased membrane pool of SDC-4 did not translate into a parallel increase in its shedding but into a decrease, suggesting that hypoxia actively restrains SDC-4 shedding beyond what would be expected from substrate availability alone. Two questions followed from these observations. First, which transcription factor drives the hypoxia-induced upregulation of SDC-4 mRNA? Second, through which mechanism does hypoxia limit SDC-4 shedding despite the increased amount of SDC-4 present at the membrane?

### 3.3 HIF-2α mediates hypoxia-induced SDC-4 upregulation

Both HIF-1α and HIF-2α bind hypoxia response elements and act as the two principal transcription factors activated by oxygen deprivation. As the SDC-4 promoter itself contains a putative hypoxia response element, we sought to determine which of these two factors was responsible for the hypoxia-induced increase in SDC-4 mRNA observed in HUVECs.

At the mRNA level, HIF-1α progressively decreased with hypoxia duration, reaching a 58 ± 14% decrease at 24 h (**Figure 3A**), while HIF-2α mRNA remained essentially stable throughout the time-course (**Figure 3B**). At the protein level, however, the two factors showed markedly different profiles. Indeed, HIF-1α protein was significantly increased by 2.8 ± 0.5-fold after 4 h of hypoxia, an induction that proved transient since HIF-1α became undetectable from 16 h onward (**Figure 3C**). HIF-2α protein, by contrast, was already strongly increased at 4 h by 21 ± 3.7-fold, at 8 h by 22 ± 7.3-fold, at 16 h by 26 ± 2.9-fold to reach a 34 ± 6-fold at 24 h compared to normoxic condition (**Figure 3D**). Differences among HIF-1α and HIF-2α variations of mRNA and protein levels were observed. In one hand, HIF-1α protein induction was evidenced early after 4 h or 8 h of hypoxia, conversely to its decreased mRNA levels. In the other hand, HIF-2α protein accumulated markedly while its mRNA level remained stable, indicating that HIF-2α is primarily regulated at the protein level under hypoxia, consistent with the known oxygen-dependent control of HIF stability.

**FIGURE 3.**
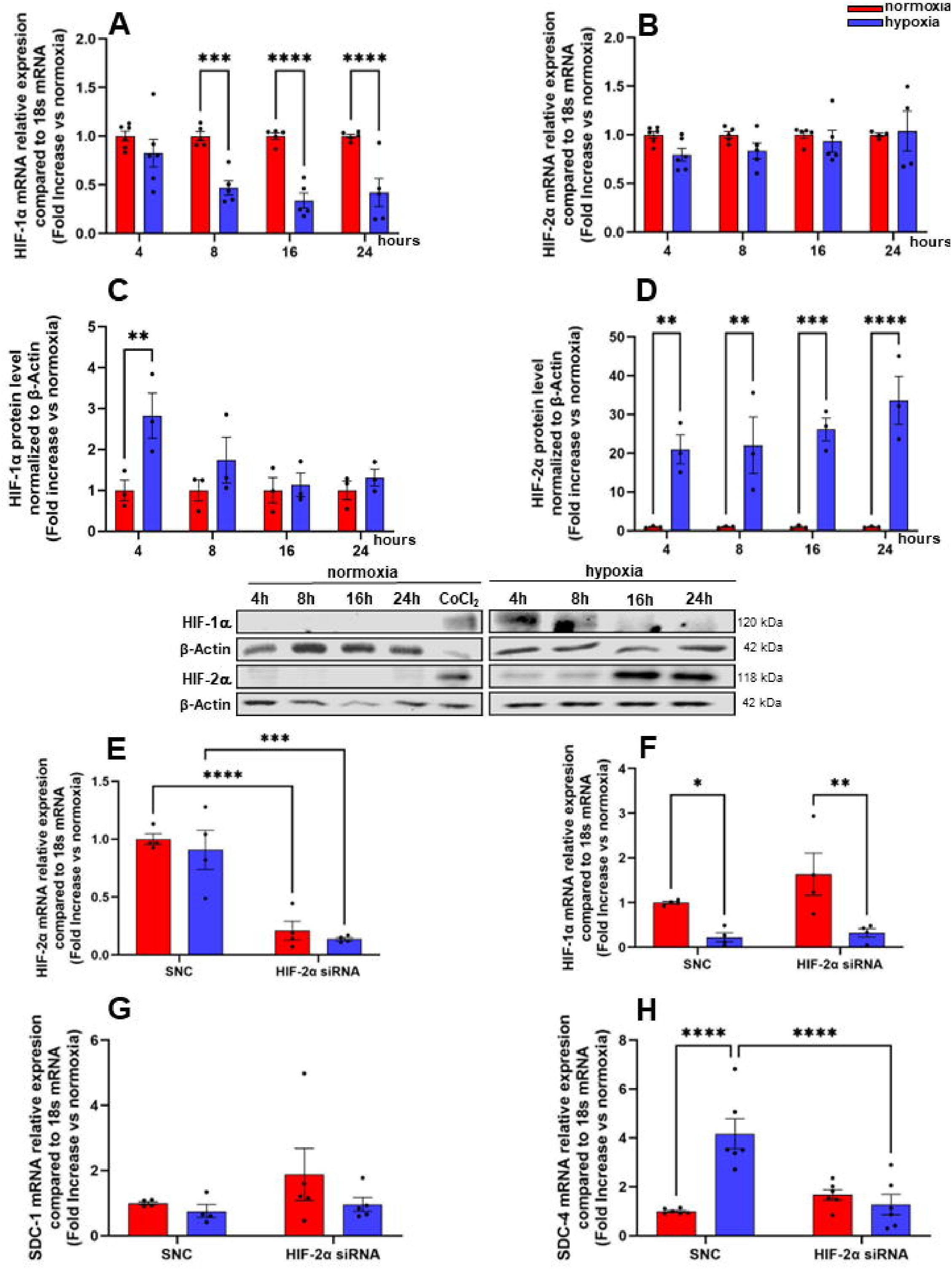
HIF-2α mediates hypoxia-induced SDC-4 upregulation in HUVECs. (A-B) RT-qPCR quantification of HIF-1α (A) and HIF-2α (B) mRNA in HUVECs under normoxia (red) and hypoxia (blue) at 4, 8, 16, and 24 h, normalized to 18S mRNA and expressed as fold increase vs normoxia. (C-D) Western blot quantification of HIF-1α (C) and HIF-2α (D) protein levels in HUVECs under normoxia and hypoxia at 4, 8, 16, and 24 h, normalized to β-actin and expressed as fold increase vs normoxia. Representative western blots shown below, with CoCl_2_-treated cells as positive control. (E-F) RT-qPCR quantification of HIF-2α (E) and HIF-1α (F) mRNA in HUVECs transfected with scramble negative control (SNC) or HIF-2α siRNA, under normoxia (red) and hypoxia (blue) for 24 h, normalized to 18S mRNA and expressed as fold increase vs normoxia. (G-H) RT-qPCR quantification of SDC-1 (G) and SDC-4 (H) mRNA in HUVECs transfected with SNC or HIF-2α siRNA, under normoxia and hypoxia for 24 h, normalized to 18S mRNA and expressed as fold increase vs normoxia. Data are expressed as mean ± SEM, n = 3-6 per group. Statistical significance was determined by two-way ANOVA with post-hoc test. *p < 0.05; **p < 0.01; ***p < 0.001; ****p < 0.0001.

To analyze the role of HIF-2α on SDC-4 induction, HUVECs were transfected with HIF-2α siRNA, which reduced HIF-2α mRNA by 79 ± 8% under normoxia and by 87 ± 1% under hypoxia compared with scramble negative controle (SNC) transfected cells (**Figure 3E**), without altering the hypoxia-induced decrease in HIF-1α mRNA (**Figure 3F**). Under these conditions, SDC-1 mRNA was not modulated by hypoxia or by HIF-2α knockdown (**Figure 3G**), whereas the hypoxia-induced increase in SDC-4 mRNA observed in SNC transfected cells was entirely abrogated in HIF-2α siRNA-transfected cells (**Figure 3H**).

Altogether, these results identify HIF-2α as a transcription factor responsible for the hypoxia-induced increase in SDC-4 mRNA in HUVECs. The transient nature of HIF-1α protein induction, which had already returned to baseline well before the peak of SDC-4 mRNA induction, made it an unlikely contributor to this response, although its role was not directly tested by RNA interference in this study. As SDC-4 is a major proteoglycan involved in focal adhesion formation and in the regulation of endothelial cell adhesion to the extracellular matrix, its HIF-2α-dependent induction could influence how endothelial cells adhere, migrate and organize into vascular networks under hypoxia. We therefore asked whether SDC-4 and HIF-2α were functionally required for the changes in endothelial cell migration and angiogenic capacity induced by hypoxia.

### 3.4 SDC-4 and HIF-2α are required for the hypoxia-induced decrease in HUVECs migration

Angiogenesis is a multistep process that requires endothelial cells to first migrate toward a stimulus before assembling into organized vascular structures. In order to determine this step hypoxia exerts its effect, we therefore assessed both cell migration and the ability of HUVECs to form vascular networks in a 2D-angiogenesis assay. Angiogenesis is classically viewed as a hallmark of the vascular response to hypoxia, and would therefore be expected to increase under oxygen deprivation. However, in our data, hypoxia significantly reduced the number of meshes formed in the 2D-angiogenesis assay by 45% after 24 h (24 ± 2 *vs* 13 ± 2 number of meshes) (**Figure 4A**), and HUVECs migration by 22% after 24 h (318 ± 10 *vs* 249 ± 23 cells/field), compared with normoxia (**Figure 4B**), an unexpected result that led us to further investigate its molecular basis.

**FIGURE 4.**
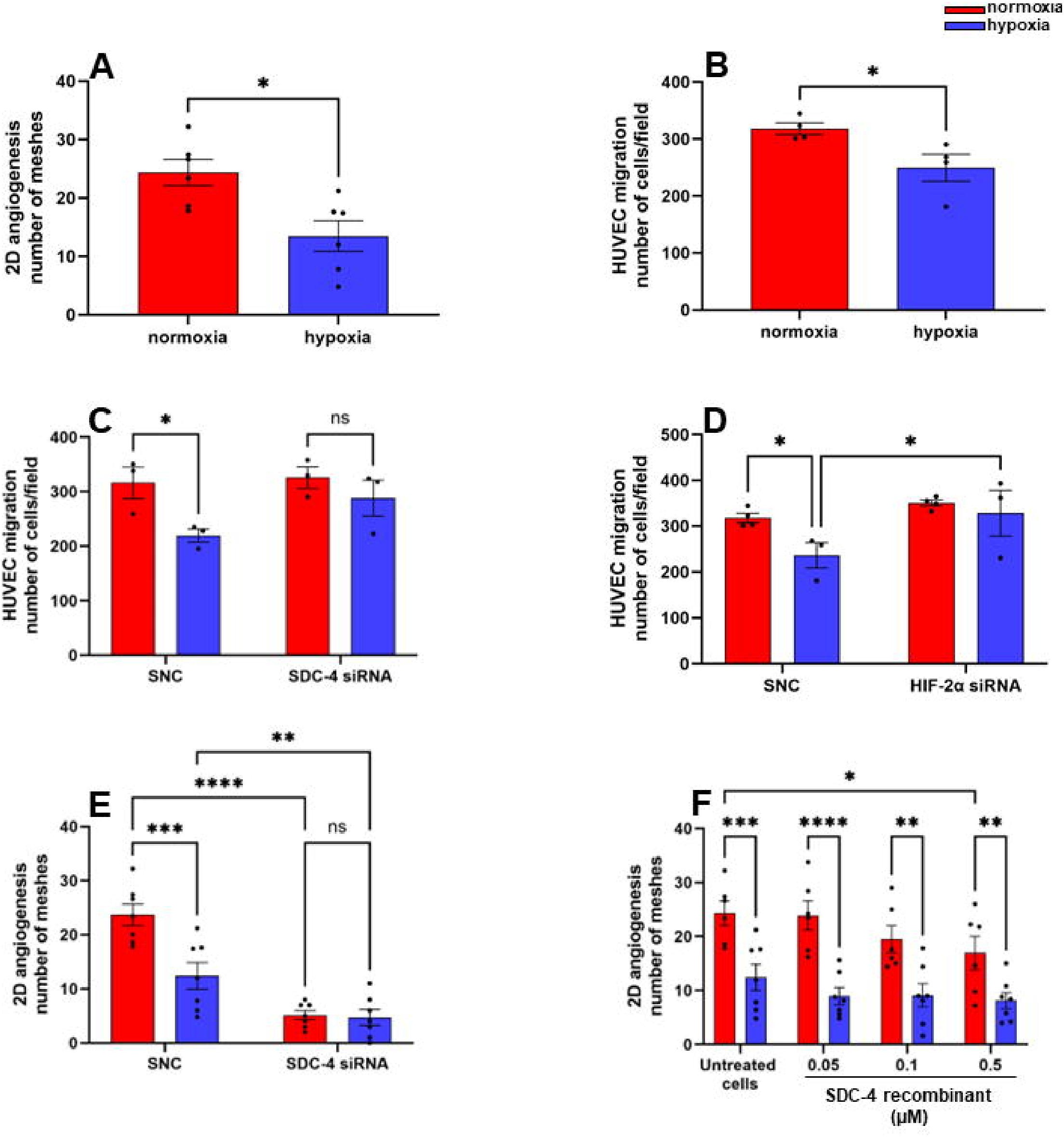
SDC-4 and HIF-2α are required for hypoxia-induced impairment of HUVECs angiogenic capacity and migration. (A) Quantification of 2D angiogenesis assay, expressed as number of meshes, in HUVECs under normoxia (red) and hypoxia (blue). (B) Quantification of HUVECs migration assay, expressed as number of cells per field, under normoxia and hypoxia. (C) Quantification of HUVECs migration assay in cells transfected with scramble negative control (SNC) or SDC-4 siRNA, under normoxia and hypoxia. (D) Quantification of HUVECs migration assay in cells transfected with SNC or HIF-2α siRNA, under normoxia and hypoxia. (E) Quantification of 2D angiogenesis in cells transfected with SNC or SDC-4 siRNA, under normoxia and hypoxia. Data are expressed as mean ± SEM, n = 3-4 per group. Statistical significance for (A-B) was determined by t-test; statistical significance for (C to E) was determined by two-way ANOVA with post-hoc test. *p < 0.05; ns, not significant.

Our data have shown that hypoxia increases SDC-4 mRNA and membrane expression while decreasing its shedding, a combination expected to result in a net accumulation of SDC-4 at the cell surface. We therefore asked whether SDC-4 itself was functionally involved in the hypoxia-induced changes in migration and angiogenic capacity.

Our results show that HUVECs migration was not significantly reduced by SDC-4 siRNA under normoxia (316 ± 28 *vs* 326 ± 19 cells/field). Under hypoxia, however, silencing SDC-4 fully prevented the decrease in migration observed in SNC transfected cells (219 ± 12 *vs* 288 ± 32 cells/field) (**Figure 4C**). As SDC-4 is regulated by HIF-2α under hypoxia, we then asked whether HIF-2α itself was similarly required. HIF-2α siRNA likewise had no effect on migration under normoxia (318 ± 20 *vs* 350 ± 13 cells/field), but it abolished the hypoxia-induced decrease in migration observed in SNC transfected cells (236 ± 47 *vs* 328 ± 86 cells/field) (**Figure 4D**). Together, these findings indicate that both SDC-4 and its HIF-2α-dependent accumulation are required for hypoxia to impair HUVECs migration, and that lowering SDC-4 levels is sufficient to counteract this effect without altering migration under baseline conditions.

We next asked whether SDC-4 similarly contributed to angiogenic capacity. SDC-4 siRNA reduced the number of meshes formed under normoxia by 79% (23 ± 5 *vs* 5 ± 2 number of meshes) compared with SNC transfected cells, revealing a role for SDC-4 in angiogenesis under baseline conditions (**Figure 4E**). This marked reduction of baseline mesh formation upon SDC-4 silencing limited our ability to further resolve any additional hypoxia-induced decrease in SDC-4 siRNA-transfected cells, and precludes a clear interpretation of the specific contribution of SDC-4 to the hypoxia-induced component of this response.

Altogether, these results show that SDC-4 and HIF-2α are required for the hypoxia-induced decrease in HUVECs migration. SDC-4 also contributes to angiogenic capacity under baseline conditions, but whether it is specifically required for the hypoxia-induced reduction in angiogenic capacity could not be resolved in this assay and will require further investigation.

### 3.5 Endocytosis regulates MMP-2-mediated SDC-4 shedding in HUVECs under hypoxia

SDC-4 shedding was decreased under hypoxia, while its membrane expression was increased over the same time frame. This contrast led us to identify the protease responsible for SDC-4 cleavage and to determine how its activity is regulated under hypoxia. SDC ectodomains are classically cleaved by MMPs, so we first examined the mRNA expression of MMP-1, MMP-2, TIMP-2 and ADAM-17 across a hypoxia time-course. TIMP-2 mRNA was transiently increased at 8 h only, by 33 ± 9% (**Figure 5C**), and MMP-1 mRNA was transiently increased only at 16 h, by 2.1 ± 0.5-fold returning to baseline levels by 24 h (**Figure 5B**). ADAM-17 mRNA was not significantly modulated at any time point (**Figure 5D**). MMP-2 mRNA, in contrast, was increased from 16 h onward and remained elevated at 24 h, reaching a 2 ± 0.4-fold increase at this later time point (**Figure 5A**). This sustained upregulation more closely aligned with the reduction in SDC-4 shedding observed after 24 h of hypoxia. Therefore, we focused our subsequent experiments on MMP-2, while acknowledging that a contribution of MMP-1 to SDC-4 shedding cannot be definitively excluded based on mRNA data alone. Because mRNA induction does not necessarily reflect enzymatic activity, we next assessed pro- and active MMP-2 in the conditioned medium by gelatin zymography. Despite the increase in MMP-2 mRNA expression, hypoxia led to a decrease, rather than an increase, in MMP-2 activity (**Figure 5E**). This discrepancy suggested the regulation of MMP-2 may occur at the post-transcriptional level. Endocytosis of MMP-2 appears as a possible explanation for the control of it is avaibility at the cell surface. To test this hypothesis, HUVECs were treated with inhibitors of distinct endocytic pathways prior to hypoxia exposure. Dynasore, which blocks dynamin-dependent endocytosis, did not significantly affect MMP-2 activity.

**FIGURE 5.**
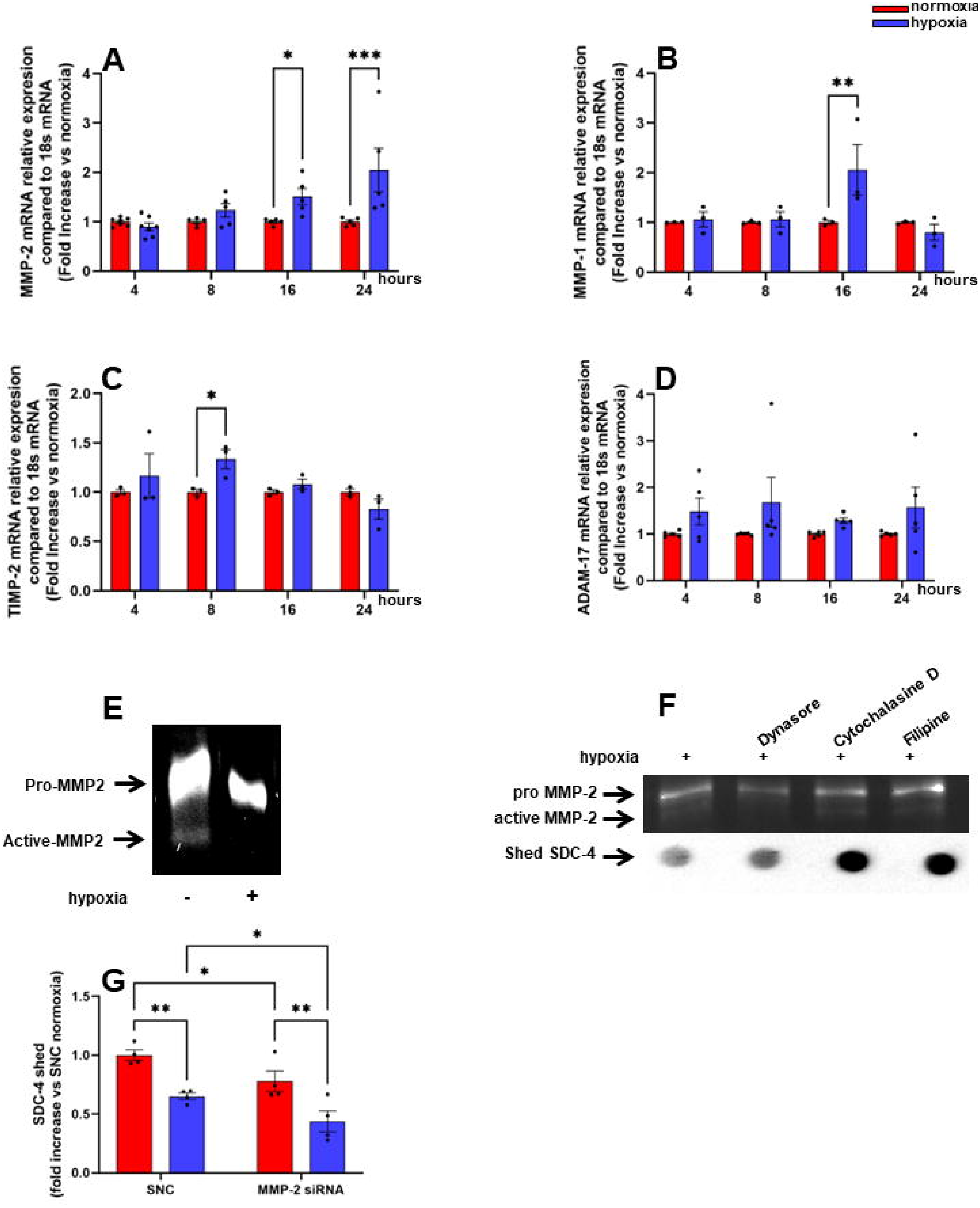
Endocytosis regulates MMP-2-mediated SDC-4 shedding in HUVECs under hypoxia. (A-D) RT-qPCR quantification of MMP-2 (A), MMP-1 (B), TIMP-2 (C), and ADAM-17 (D) mRNA in HUVECs under normoxia (red) and hypoxia (blue) at 4, 8, 16, and 24 h, normalized to 18S mRNA and expressed as fold increase vs normoxia. (E) Gelatin zymography showing pro-MMP-2 and active MMP-2 in conditioned medium from HUVECs under normoxia or hypoxia. (F) Gelatin zymography showing pro-MMP-2 and active MMP-2, and dot-blot showing shed SDC-4, in conditioned medium from HUVECs under hypoxia, treated with Dynasore, Cytochalasin D, or Filipin. (G) Dot-blot quantification of SDC-4 shedding in conditioned medium from HUVECs transfected with scramble negative control (SNC) or MMP-2 siRNA, under normoxia and hypoxia, expressed as fold increase vs SNC normoxia. Data are expressed as mean ± SEM, n = 3-6 per group. Statistical significance for (A-D) and (G) was determined by two-way ANOVA with post-hoc test. *p < 0.05; **p < 0.01; ***p < 0.001.

Cytochalasin D and Filipin, which respectively block actin-dependent phagocytosis/macropinocytosis and caveolae-mediated uptake, both significantly increased MMP-2 activity, and this increase was accompanied by a parallel rise in shed SDC-4 (**Figure 5F**). These results indicate that hypoxia restrains MMP-2 activity, and consequently SDC-4 shedding, through actin-dependent and caveolae-mediated endocytosis rather than through clathrin-dependent internalization.

To confirm that MMP-2 directly contributes to SDC-4 shedding, we silenced MMP-2 by RNA interference. Under normoxia, MMP-2 siRNA reduced SDC-4 shedding by 23 ± 8% compared with SNC transfected cells, establishing a baseline role for MMP-2 in SDC-4 shedding. This effect was even more pronounced under hypoxia, where MMP-2 siRNA reduced SDC-4 shedding by 66 ± 8% (**Figure 5G**), further supporting a central role for MMP-2 in the hypoxia-induced regulation of SDC-4 shedding.

Altogether, these results show that hypoxia increases MMP-2 transcription while simultaneously limiting its activity at the cell surface through actin- and caveolae-dependent endocytosis. This mechanism accounts for the reduced SDC-4 shedding observed under hypoxia, and identifies MMP-2 endocytosis as a key regulatory node linking hypoxia to endothelial SDC-4 handling.

## Discussion

Ischemic vascular diseases involve cell hypoxia and require angiogenesis to regenerate damaged tissue. As a key interface between the vessel wall and its environment, endothelial glycocalyx, comprises, among others, SDC-1 expressed by multiple vascular cell types and SDC-4 predominantly expressed by endothelial cells (Vuong et al. 2015). Since in our *ex-vivo* rat aorta model, hypoxia redistributed SDC-4 but not SDC-1 from the intima toward the media. This effect was observed in a larger proportion for SDC-4 expression, we therefore focused subsequent *in vitro* mechanistic work on SDC-4. The unchanged SDC-1 mRNA and the increased SDC-1 shedding suggests that its redistribution reflects a post-transcriptional or shedding-related mechanism, with a functional significance. SDC actively shape vascular smooth muscle cell (VSMC) phenotype: SDC-1-deficient VSMC show reduced contractile marker expression (Chaterji et al. 2014), and SDC-4 promotes the contractile phenotype via RhoA signaling (Yao et al. 2024). Given the paracrine and contact-dependent crosstalk between endothelial and VSMC central to vascular remodeling (Méndez-Barbero et al. 2021), the hypoxia-induced SDC relocalization we observe may represent an early step by which endothelial SDC reach and influence the media, contributing to phenotypic switching. The regulation of SDC-4 shedding under hypoxia remains under investigation to assess the join role of aortic wall cell types. Indeed, our HUVEC model, which did not preserve the cellular heterogeneity of ex-vivo tissue, limited our ability to address this question.

However, isolated HUVECs allow us to determine whether SDC-4 regulation is endothelial-intrinsic or depends on other cell types. Hypoxia decreased SDC-1 mRNA without affecting its membrane expression, but increased both SDC-4 mRNA and membrane expression. This opposite regulation of SDC-1 and SDC-4 has also been reported with LPS or IL-1β cell treatment (Vuong et al. 2015) and in fucoidan-treated endothelial cells (Haddad et al. 2015), suggesting a shift toward a SDC-4-dominated surface may reflect a general endothelial stress response rather than a hypoxia-specific one. This shift may be relevant to ischemic disease. In a mouse myocardial infarction model, SDC-4 deficiency increases cardiac rupture, reduces capillary density and impairs healing. Overexpression of soluble SDC-4 similarly worsens outcome, since it acts as a dominant-negative inhibitor of membrane-bound SDC-4 signaling. Together, these findings indicate that the membrane-retained pool specifically supports repair (Matsui et al. 2011). This pro-angiogenic role during cardiac repair appears to contrast with the anti-migratory effect attributed to SDC-4 under hypoxia. The tension may reflect differences in scale and timing: cardiac repair unfolds over days and involves multiple cell types, whereas our results describe an early (<24 h), cell-autonomous endothelial response. We propose that the initial restraint on migration corresponds to this early adhesive phase, preceding the later multicellular phase in which SDC-4 supports capillary growth. Separately, higher circulating SDC-4 in ST-elevation myocardial infarction patients is associated with greater myocardial salvage and less ventricular dilatation (Andrup et al. 2024). This is consistent with a favorable role for SDC-4 after ischemic injury; the endothelial shift we observe combines increased membrane SDC-4 with reduced shedding. This shift could reinforce a similar reparative pool. Whether this SDC-1/SDC-4 balance is causal to repair or merely a transcriptional consequence of hypoxia remains to be determined.

We next asked which hypoxia-inducible factor drives SDC-4 induction. HIF-1α and HIF-2α were both stabilized early, but HIF-1α induction was transient (baseline by 16 h) while HIF-2α accumulated throughout, consistent with the HIF switch described in endothelial and other cell types (Bakleh et Al Haj Zen 2025; Reiterer et al. 2019). HIF-2α siRNA abolished the hypoxia-induced increase in SDC-4 mRNA, while SDC-1 mRNA was unaffected by hypoxia or HIF-2α knockdown, supporting a specific role for HIF-2α. HIF-1α impact was not directly tested by RNA interference, which is a limitation. However, its transient stabilization, already resolved before SDC-4 mRNA peaked, makes a major contribution unlikely. Other studies implicate HIF-1α alone (Fujita et al. 2014; Koike et al. 2004) or cooperative HIF-1α/HIF-2α action in SDC-4 regulation in other contexts, such as colon carcinoma cells (Koike et al. 2004). HIF isoforms specificity does not always depend solely on direct HRE binding but can involve cooperating transcription factors, as shown for other HIF-2α targets (Wang et al. 2010); whether this applies here, and whether HIF-2α or NF-κB bind their putative SDC-4 promoter response elements directly remain open questions.

Given HIF-2α-dependent SDC-4 induction and its known role in adhesion and migration, we examined functional consequences for migration and network formation. Hypoxia’s effect on angiogenesis is debated and depends on oxygen tension and duration: near-anoxic conditions increase endothelial migration and angiogenesis, whereas hypoxia decreases migration and network formation, which is in line with the results observed at 1% O_2_ for 24 h. This heterogeneity likely reflects a time-dependent adaptive response: endothelial cells may first prioritize survival (**Supplementary Figure 2**), reducing migration, before a later, neo-angiogenic phase. SDC-4 silencing had no effect on migration under normoxia but fully prevented its hypoxia-induced decrease. This is consistent with this two-step model: SDC-4’s role in focal adhesion formation (Gopal et al. 2010) could stabilize the vessel wall early in hypoxia, favoring survival over sprouting, an autocrine adhesive function compatible with the paracrine role proposed above for syndecan relocalization. This apparent lack of normoxic effect should be read against a mixed literature: SDC-4 silencing enhances migration in some models by increasing VEGF-A availability (Lambert et al. 2020), but reduces migration and tube formation in response to pro-angiogenic stimuli in others (Sun et al. 2021), suggesting the functional outcome of SDC-4 depletion depends on external stimuli and ECM context. This may explain why silencing alone did not affect baseline migration here, yet became necessary once hypoxia engaged HIF-2α-dependent SDC-4 induction. For network formation, SDC-4 silencing markedly reduced mesh number even under normoxia, revealing a baseline angiogenic role. This precluded resolving a hypoxia-specific contribution, a question left for future work. As HIF-2α regulates SDC-4, HIF-2α’s role to vascular morphogenesis was investigated. HIF-2α knockdown impairs vessel maturation and mice lacking endothelial HIF-2α show impaired vasculogenesis after hind limb ischemia (Skuli et al. 2012). In contrast, HIF-1α deletion does not affect vascular development despite perturbing tumor angiogenesis (Skuli et Simon 2009). Transcriptomic data further show that HIF-1α mainly drives metabolic reprogramming in HUVECs, while HIF-2α is more specifically linked to angiogenesis, migration and ECM remodeling (Bartoszewski et al. 2019), consistent with the functional role we attribute to HIF-2α through SDC-4.

Under hypoxia, SDC-4 shedding was decreased in HUVEC cell, without affecting SDC-1 shedding whereas in the intact rat aorta only SDC-1 shedding was significantly increased. Rather than a contradiction, this may reflect a genuine arterial/venous difference: venous endothelial cells are more resistant to heparan sulfate shedding under inflammatory stress than arterial cells (Milusev et al. 2023). The aorta also contains smooth muscle cells and fibroblasts secreting their own sheddases, whose hypoxia-influenced paracrine signals could further explain the increased SDC-1 shedding seen only in this tissue. SDC ectodomains are shed by several MMPs and ADAMs at well-characterized cleavage sites (Manon-Jensen et al. 2013). SDC-4 shedding by ADAMTS1 near the first GAG attachment domain disrupts adhesion and promotes migration (Rodríguez-Manzaneque et al. 2009). The resulting soluble ectodomain retains its GAG chains and growth-factor-binding capacity (Gondelaud et Ricard-Blum 2019), supporting roles in growth factor signaling, ECM contraction or protease sequestration relevant to wound healing, angiogenesis and inflammation (Manon-Jensen et al. 2013).

As MMP-2 is a major SDC-4 sheddase, we examined its regulation under hypoxia. MMP-2 mRNA increased while gelatinolytic activity decreased, contrasting with increased MMP-2 activity reported under more severe, prolonged hypoxia (Ben-Yosef et al. 2002) but consistent with hypoxia-induced clathrin-independent and caveolin-1-dependent MMP-2 endocytosis described in renal tubular cells (Yu et al. 2017). Pharmacological inhibitors showed this restraint on MMP-2 activity and SDC-4 shedding involved actin-dependent, caveolae-mediated endocytosis rather than clathrin-dependent internalization; a genetic approach targeting caveolin-1 could add specificity in future work. We cannot exclude other contributing mechanisms: TIMP-2 mRNA, a direct MMP-2 inhibitor, rose transiently at 8 h but had returned to baseline by the time reduced MMP-2 activity and shedding were measured, so an early contribution cannot be ruled out and warrants a TIMP-2 silencing approach.

Altogether, hypoxia increased SDC-4 mRNA *via* HIF-2α and SDC-4 endothelial surface combined with restrained shedding through MMP-2 endocytosis. This membrane SDC-4 is required for the hypoxia-induced decrease in endothelial migration, limiting angiogenesis, and may contribute to SDC redistribution toward the media and the broader vascular response to ischemic stress. Rather than a simple target to inhibit or promote cell mechanisms, SDC-4 may require time- and context-dependent modulation: preserving its protective, adhesive function early after ischemia while allowing its down-regulation once a migratory, angiogenic program takes over. Clarifying the timing of this transition will be an important step toward exploiting the HIF-2α/SDC-4 axis therapeutically in ischemic vascular diseases such as myocardial infarction and atherosclerosis.

## Data Availability Statement

The data that support the findings of this study are available in the Materials and Methods, Results, and/or Supplemental Material of this article.

## Author Contributions

AB and KB should be considered joint first authors.

AB conceptualized and initiated the project, was involved in planning and designing experiments, performed and analyzed data, writing the first draft; KB analyzed and interpreted data, generated figures, wrote the manuscript; MN and NM performed the experiments, assisted in analyzing, and interpreting data and in generating figures. JBF was involved in investigation and methodology; HH ensured formal analysis, funding acquisition, validation, writing - review and editing; OH was involved in methodology, formal analysis; OO and NC supervised the implementation of all experiments and the completion of the study. EB supervised the methodology and validated the experiments in hypoxia; VB ensured validation, writing - review and editing; CLM conceptualization, supervised, acquired funding, wrote original draft; AS, conceptualized, administrated the project, supervised, wrote, reviewed and edited.

## Acknowledgments

We acknowledge Debost H and Carlot C for the experiments realized during their master’s internship. We wish to thank the TisCel13 platform from Sorbonne Paris Nord University for its technical assistance. This manuscript was grammatically corrected using AI assistance to ensure correct translation in English (Claude AI).

## Abbreviations

ADAM-17: A Disintegrin And Metalloproteinase Domain 17
ADAMTS1: A Disintegrin And Metalloproteinase With Thrombospondin Motifs 1
cDNA: complementary DNA
CS: Chondroitin Sulfate
Cyto-D: cytochalasin D
Dyna: dynasore
ECM: Extracellular Matrix
Ext: Exostosin
FAK: Focal Adhesion Kinase
FGF-2: Fibroblast Growth Factor
GSL: Gibberellin Stimulated-Like protein-1
GAG: Glycosaminoglycans
HIF: Hypoxia Inducible Factors
HPLC: High Performance Liquid Chromatography
HPSE: Heparanase
HRE: Hypoxia Responsive Element
HS: Heparan Sulfate
HSPG: Heparan Sulfate Proteoglycans
HUVECs: Human Umbilical Vein Endothelial Cells
IHC: Immunohistochemistry
MMPs: Matrix Metalloproteinases
NDST-1: *N*-Deacetylase *N*-Sulfotransferases
PHD: Prolylhydroxylases
pO_2_: oxygen pressure
RANTES: CC-chemokine Regulated upon Activation, Normal T-cell Expressed and Secreted
RT-PCR: Real Time Polymerase Chain Reaction
SDC: Syndecans
siRNA: Small-interfering RNA
Sulf: Sulfatase
TIMP: Tissue Inhibitors Of Metalloproteinases
VEGF: Vascular Endothelial Growth Factor

