## Supplementary figures and images for "MMP-2 endocytosis contributes to reduced angiogenesis and syndecan-4 shedding under hypoxia"

### Supplemental Figure 1

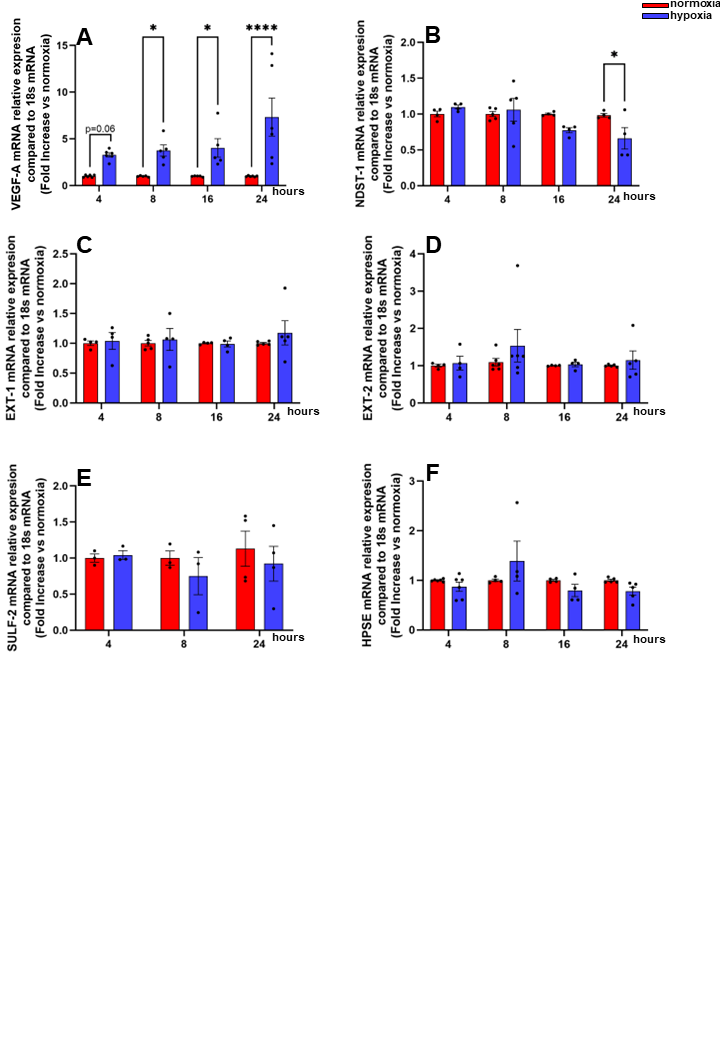

### Supplemental Figure 2

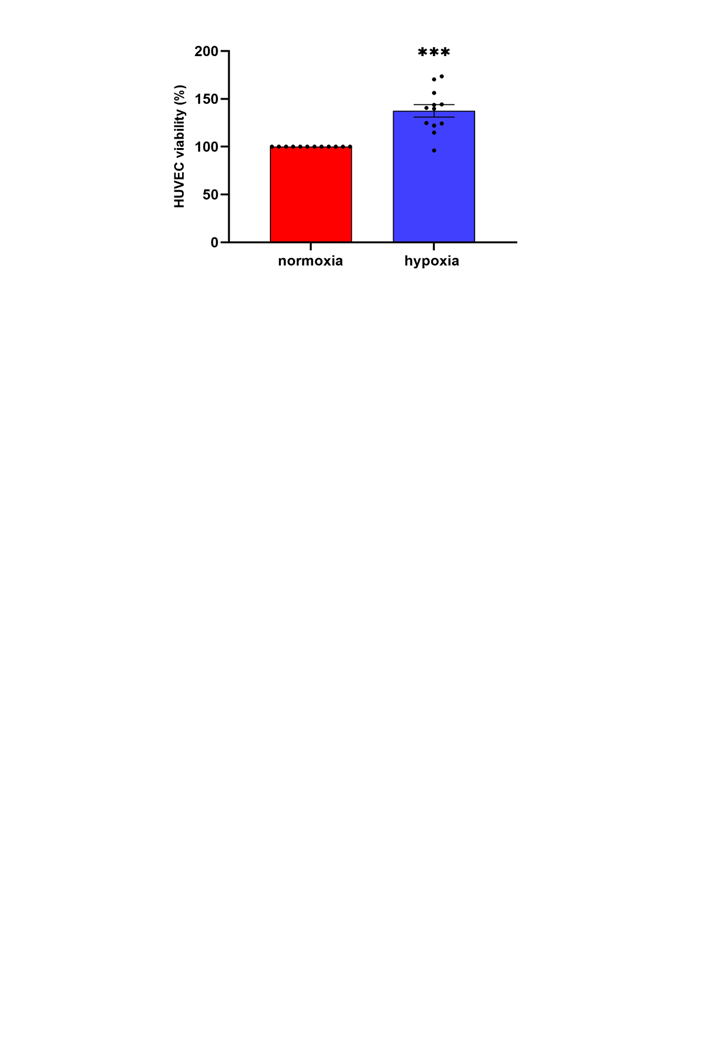
